# Genome-wide DNA Methylation Remodeling is a Shared Feature of Decompensated Right Ventricular Failure in Experimental Pulmonary Hypertension

**DOI:** 10.64898/2026.12.15.774445

**Authors:** Somanshu Banerjee, Soban Umar

## Abstract

The DNA methylation landscape of right ventricular (RV) failure in pulmonary hypertension (PH) remains poorly characterized. Reduced representation bisulfite sequencing was performed on RV tissue from male Sprague-Dawley rats with monocrotaline (MCT)- or Sugen/hypoxia (SuHx)-induced PH and controls (n = 3/group). Both models exhibited elevated RV systolic pressure, RV hypertrophy, and reduced RV fractional area change. Differential methylation analysis revealed widespread, bidirectional remodeling with model-specific patterns. Differentially methylated regions predominantly mapped to intergenic and intronic sequences, accounting for 74% in each model. Integration with published RV transcriptomes from separate cohorts identified locus-specific methylation changes accompanying altered expression of genes associated with endothelial-to-mesenchymal transition, fibroblast activation, fibrosis, and extracellular matrix remodeling. These findings identify shared features and model-specific patterns of RV methylome remodeling in experimental PH-associated RV failure. Although bulk-tissue profiling and independent-cohort integration preclude cell-specific or causal inference, this study provides candidate loci for functional investigation of epigenetic mechanisms underlying maladaptive RV remodeling.

---

Right ventricular (RV) failure is the leading cause of death in pulmonary arterial hypertension (PAH) (1). While transcriptomic and proteomic profiling of RV tissue has identified dysregulated pathways, including endothelial-to-mesenchymal transition (EndMT), fibrosis, inflammation, and metabolic reprogramming (2,3), the upstream epigenetic regulatory mechanisms governing these molecular changes remain largely unexplored. DNA methylation fundamentally reprograms cardiac metabolic gene expression in left ventricular heart failure (4), high-throughput Reduced Representation Bisulfite Sequencing (RRBS) and global profiling reveal that unique differentially methylated regions (DMRs) correlate directly with transcriptomic regulation and drive pulmonary vascular and immune dysfunction (5–12). Further, candidate-gene studies have simultaneously implicated DNMT1-mediated epigenetic memory in RV fibroblasts from patients with PH (13). However, no genome-wide methylome profiling of RV has been performed to track the significant DMR and DMS remodeling across critical genes governing EndMT and myocardial fibrosis in the setting of PH-induced RV failure. Here, we present the first unbiased RRBS DNA methylome map of RV tissue from two established rat models of PH-induced decompensated RV failure (Fig. 1).

**Figure 1.**
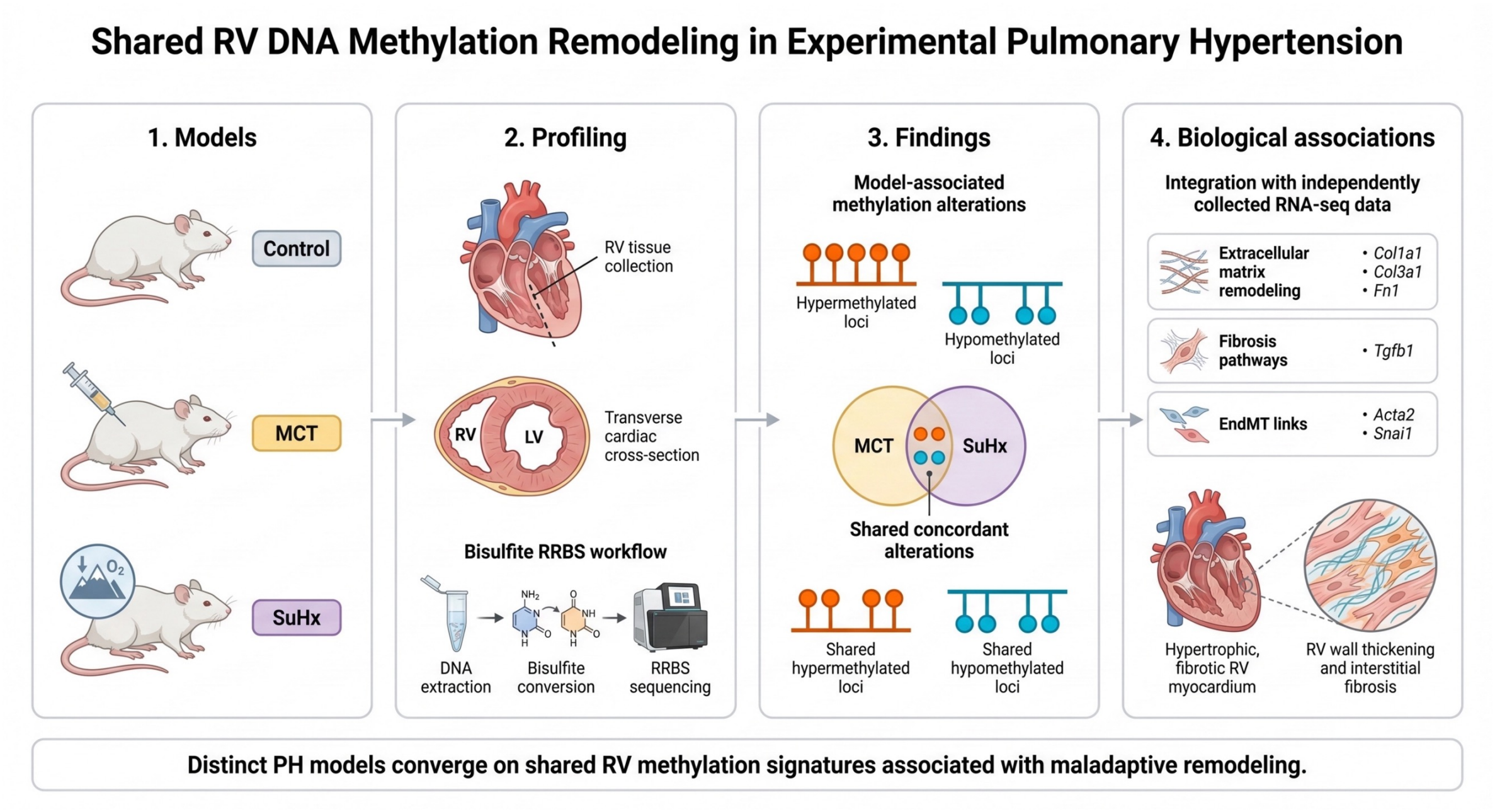
Shared Right Ventricular DNA Methylation Remodeling in Experimental Pulmonary Hypertension. Reduced representation bisulfite sequencing (RRBS) of right ventricular (RV) tissue from control rats and monocrotaline (MCT) and Sugen/hypoxia (SuHx) models of pulmonary hypertension-associated decompensated RV failure identifies model-associated and shared, directionally concordant DNA methylation changes. Pathway analysis and integration with independently generated RV RNA-sequencing datasets associate these methylation signatures with extracellular matrix remodeling and fibrosis-related transcriptional changes. These findings highlight convergent epigenetic remodeling across distinct experimental models and nominate candidate regulatory pathways for mechanistic investigation. Methylation-transcription relationships represent cross-dataset associations rather than evidence of direct regulation or causality. Abbreviations: MCT, monocrotaline; PH, pulmonary hypertension; RRBS, reduced representation bisulfite sequencing; RV, right ventricle; SuHx, Sugen/hypoxia.

All animal procedures were approved by the institutional animal care committee and conformed to NIH guidelines. Adult male Sprague-Dawley rats were randomized to three groups: **(1)** saline-injected controls (CTRL, n = 3); **(2)** monocrotaline (MCT, 60 mg/kg subcutaneous, n = 3); and **(3)** Sugen/hypoxia (SuHx; SU5416 20 mg/kg subcutaneous followed by 3 weeks of 10% O_2_ and 2 weeks of normoxia, n = 3). PH and RV dysfunction were confirmed by right heart catheterization and echocardiography (Fig. 2A-D). RV free wall tissue was snap-frozen at sacrifice. Genomic DNA was extracted using Quick-DNA 96 Plus Kit (D4070; Zymo Research), and RRBS libraries were prepared using MspI digestion, processed for bisulfite conversion, and Illumina sequencing (14). Because RRBS preferentially captures CpG-rich regions rather than the entire genome uniformly, this approach is particularly suited for detecting methylation changes in promoters, CpG islands, intragenic regulatory regions, and distal regulatory elements that may influence disease-associated gene expression programs. Thus, Fig. 3A establishes the technical framework for identifying differentially methylated sites (DMS) and regions (DMR) that may underlie maladaptive RV remodeling. Bismark was used to align the reads to the rat genome and to quantify methylation percentages. MethylKit was then used to identify DMR and DMS using a minimum methylation difference of ≥25% and a q-value <0.01. RV RNA-seq data were analyzed (2) in parallel to enable integrated methylome–transcriptome analysis.

**Figure 2.**
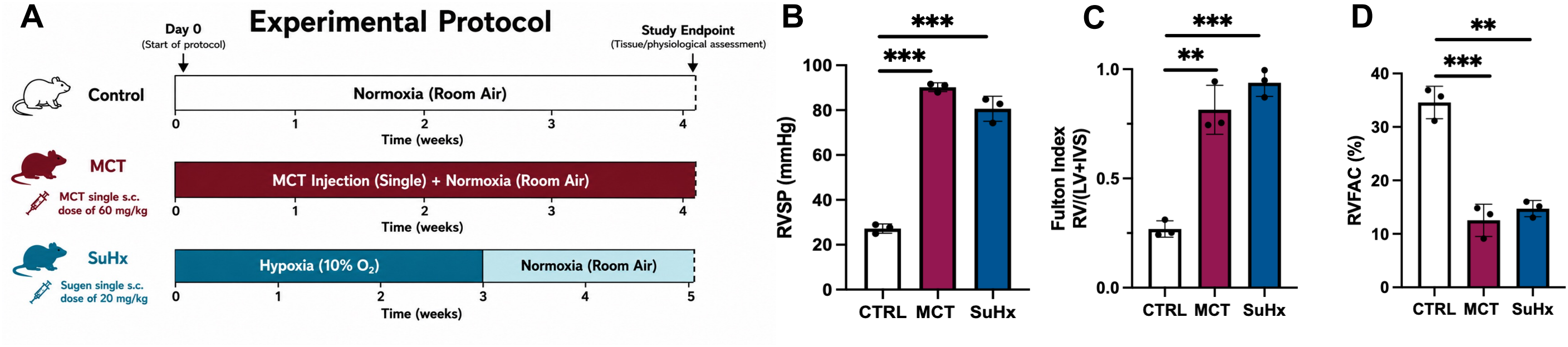
Experimental design and physiological validation of decompensated right ventricular failure in monocrotaline and Sugen/hypoxia models of pulmonary hypertension. **(A)** Experimental protocol of monocrotaline (MCT)- and Sugen/hypoxia (SuHx)-induced decompensated PH-RVF. Control rats were maintained under normoxic room-air conditions. MCT rats received a single subcutaneous monocrotaline injection and were maintained under normoxia for 4 weeks. SuHx rats received a single subcutaneous Sugen injection, were exposed to hypoxia for 3 weeks, and returned to normoxia for 2 weeks before terminal echocardiography and catheterization. Both models developed severe PH-RVF, as shown by increased RVSP **(B)**, elevated Fulton index **(C)**, and reduced RVFAC **(D)**. Bars represent group means with individual rats shown as data points; significance is indicated on the graphs (**P < 0.01, ***P < 0.001).

**Figure 3.**
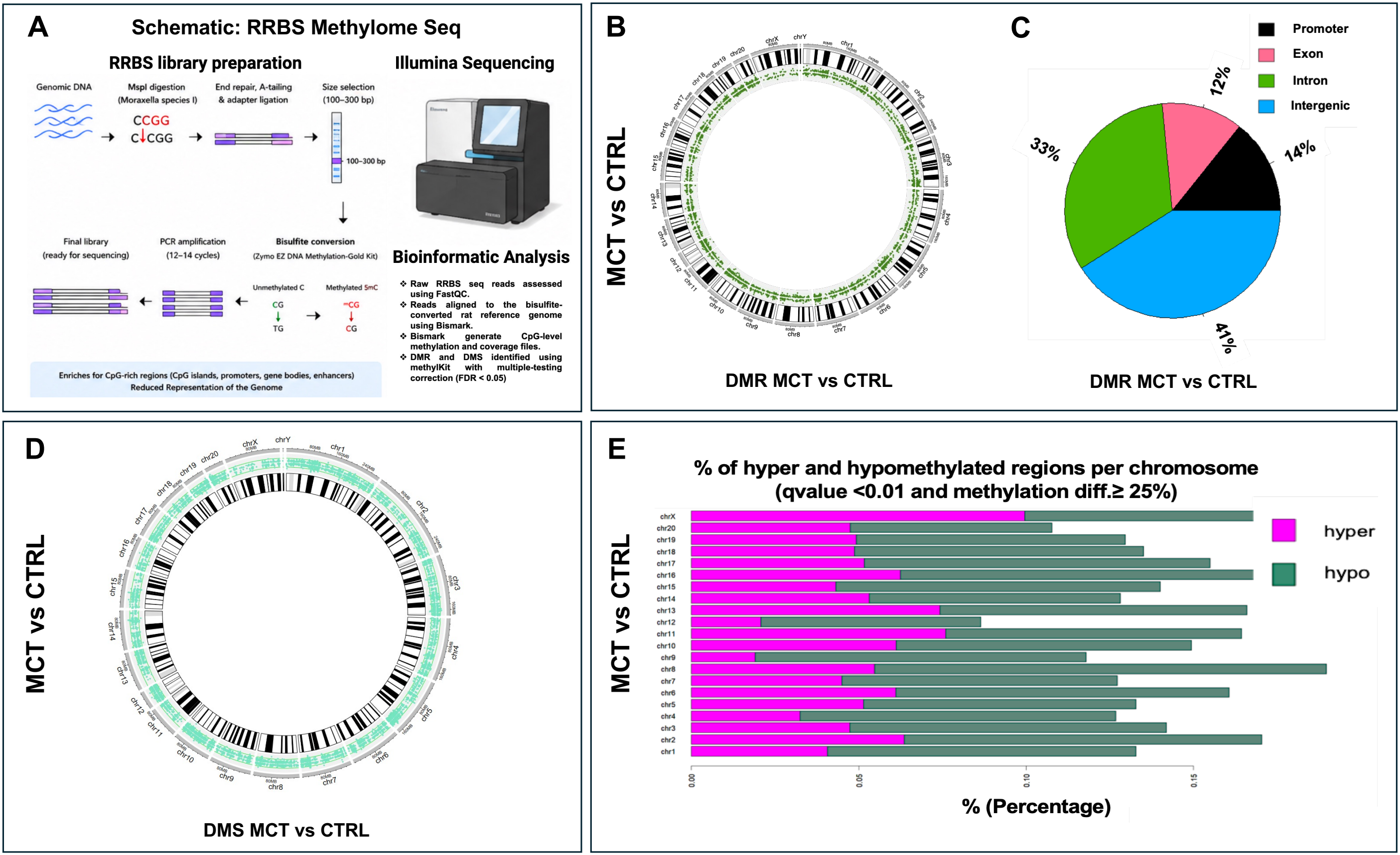
RRBS methylome profiling reveals widespread DNA methylation remodeling in MCT-induced severe rat model of decompensated PH-RVF. **A.** RRBS methylome workflow. Genomic DNA from MCT-induced decompensated RVs (dRVs) was enzymatically digested, adapter-ligated, size-selected, bisulfite-converted, PCR-amplified, and sequenced. Reads were processed through quality assessment, adapter trimming, bisulfite-reference alignment, methylation extraction, CpG-level quantification, and downstream identification of differentially methylated sites (DMSs) and regions (DMRs). Circos plots show chromosomal distributions of DMRs **(B)** and DMSs **(D)**, demonstrating broad methylation remodeling. The DMR annotation pie chart **(C)** shows distribution across promoter, exon, intron, and intergenic regions, with many DMRs in intronic and intergenic compartments. The chromosome-level bar graph **(E)** shows hypermethylated and hypomethylated regions in MCT versus control using q value < 0.01 and methylation difference ≥ 25%; hypermethylation is shown in magenta and hypomethylation in green.

MCT and SuHx rats demonstrated significantly increased RVSP and Fulton Index, and significantly reduced RVFAC compared to CTRL (Fig. 2B-D). In MCT-induced PH-RVF, the methylome showed extensive remodeling across the RV genome (Fig. 3). The DMR circos plot demonstrates that methylation changes were distributed across multiple chromosomes rather than restricted to a few loci, indicating a broad epigenetic response. Importantly, genomic annotation revealed that most DMRs were located outside classical promoter regions, with 41% mapping to intergenic regions and 33% to introns, compared with only 14% in promoters and 12% in exons. This distribution suggests that MCT-induced PH-RVF is driven, at least in part, by remodeling of noncoding regulatory landscapes rather than promoter methylation alone. Biologically, this is important because intergenic and intronic methylation changes often occur within enhancer-like or cell-state regulatory elements and may therefore influence EndMT, fibroblast activation, fibroblast-to-myofibroblast transition (FMT), vascular remodeling, and inflammatory signaling programs.

At the CpG-site level, MCT RVs also showed widespread DMS across chromosomes. The chromosome-level summary of highly regulated regions, defined by q-value <0.01 and methylation difference ≥25%, showed both hypermethylated and hypomethylated regions, but hypomethylated regions appeared prominent across many chromosomes. This pattern suggests that MCT-induced RVF may involve broad loss of methylation at disease-responsive regulatory regions, potentially enabling activation of maladaptive remodeling genes. At the same time, the presence of hypermethylated regions indicates that the MCT methylome is not simply globally demethylated; rather, it reflects a coordinated and bidirectional epigenetic remodeling process in which some regulatory regions may become activated through hypomethylation, while others may become silenced through hypermethylation. This combination of methylation loss and gain is consistent with a complex disease-state transition in the failing RV.

In SuHx-induced PH-RVF, RRBS analysis also revealed widespread RV methylome remodeling, but the pattern was not exactly identical to MCT (Fig. 4). Similar to MCT, SuHx-associated DMRs were broadly distributed across the genome and were predominantly located in non-promoter regions, with 40% mapping to intergenic regions and 34% to introns, while promoters and exons each accounted for approximately 13%. This near-parallel distribution indicates that both MCT and SuHx models converge on shared RV epigenetic remodeling, preferentially in noncoding and intragenic regulatory regions rather than being dominated by promoter methylation. This finding supports the concept that RV failure involves reprogramming of regulatory architecture. However, the SuHx DMS profile showed a distinct chromosomal and directional methylation pattern compared with MCT. The DMS circos plot and chromosome-level analysis revealed a mixed landscape of hypermethylated and hypomethylated regions. This model-specific methylation architecture likely reflects biological differences between the two PH-RVF models.

**Figure 4.**
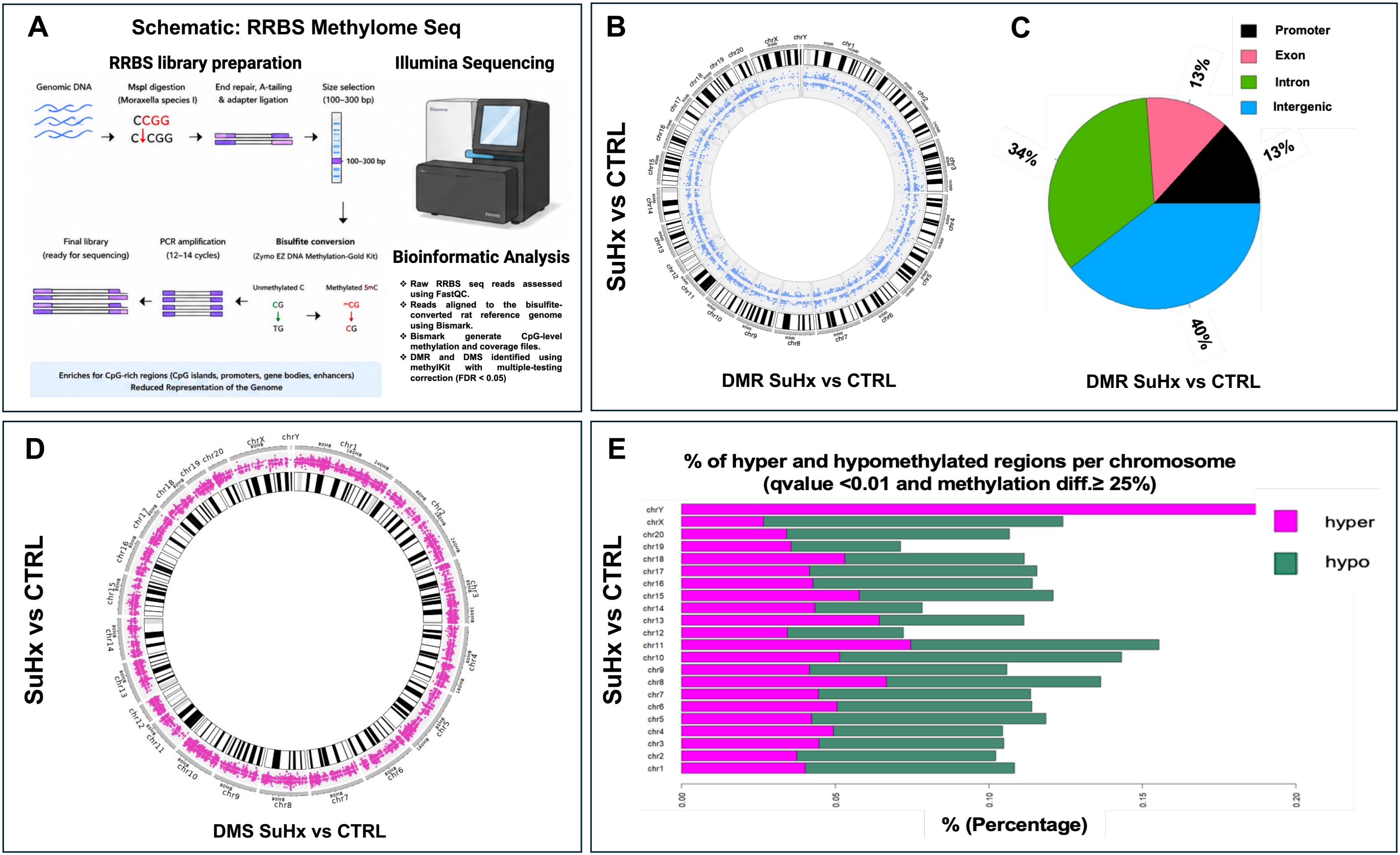
RRBS methylome profiling reveals widespread DNA methylation remodeling in SuHx-induced severe rat model of decompensated PH-RVF. **(A)** RRBS methylome workflow. Genomic DNA from SuHx-induced decompensated RVs (dRVs) was enzymatically digested, adapter-ligated, size-selected, bisulfite-converted, PCR-amplified, and sequenced. Reads were processed through quality assessment, adapter trimming, bisulfite-reference alignment, methylation extraction, CpG-level quantification, and downstream identification of differentially methylated sites (DMSs) and regions (DMRs). Circos plots show chromosomal distributions of SuHx-associated DMRs **(B)** and DMSs **(D)**, while the annotation pie chart **(C)** shows DMR localization across promoter, exon, intron, and intergenic regions. The chromosome-level bar graph **(E)** quantifies hypermethylated and hypomethylated regions using the same thresholds, revealing a distinct but similarly widespread SuHx methylation signature.

Fig. 5 integrates the gene expression changes with average DMS and DMR changes for selected remodeling-associated genes in MCT and SuHx RVs compared with controls. In MCT versus control RVs, many genes linked to EndMT, fibrosis, vascular, and extracellular matrix (ECM) remodeling showed coordinated transcriptional upregulation, including Snai1, Loxl2, Tgfb1, Tgfb2, Col1a1, Col3a1, Mmp2, Timp1, Timp2, Pdgfb, Fn1, Postn, Spp1, Serpine1, Vim, and S100a4. In SuHx versus control RVs, a related but distinct methylome–transcriptome pattern was observed. SuHx RVs also showed increased expression of core remodeling genes, including Snai1, Loxl2, Tgfb1, Tgfb2, Timp1, Timp2, Pdgfrb, Postn, Spp1, Acta2, Cfl2, S100a4, Vim, and epigenetic regulators such as Kdm1a. The accompanying DMS and DMR tracks demonstrate that many of these upregulated genes also harbor methylation changes, suggesting that SuHx-induced RV remodeling is associated with coordinated epigenetic and transcriptional reprogramming. These integrated data suggest that MCT and SuHx RV maladaptation and failure share activation of a common EndMT, fibroblast activation, FMT, and ECM-remodeling-associated transcriptional programs, and their epigenetic regulation, while each model retains distinct methylation signatures that may reflect different upstream disease mechanisms and remodeling trajectories.

**Figure 5.**
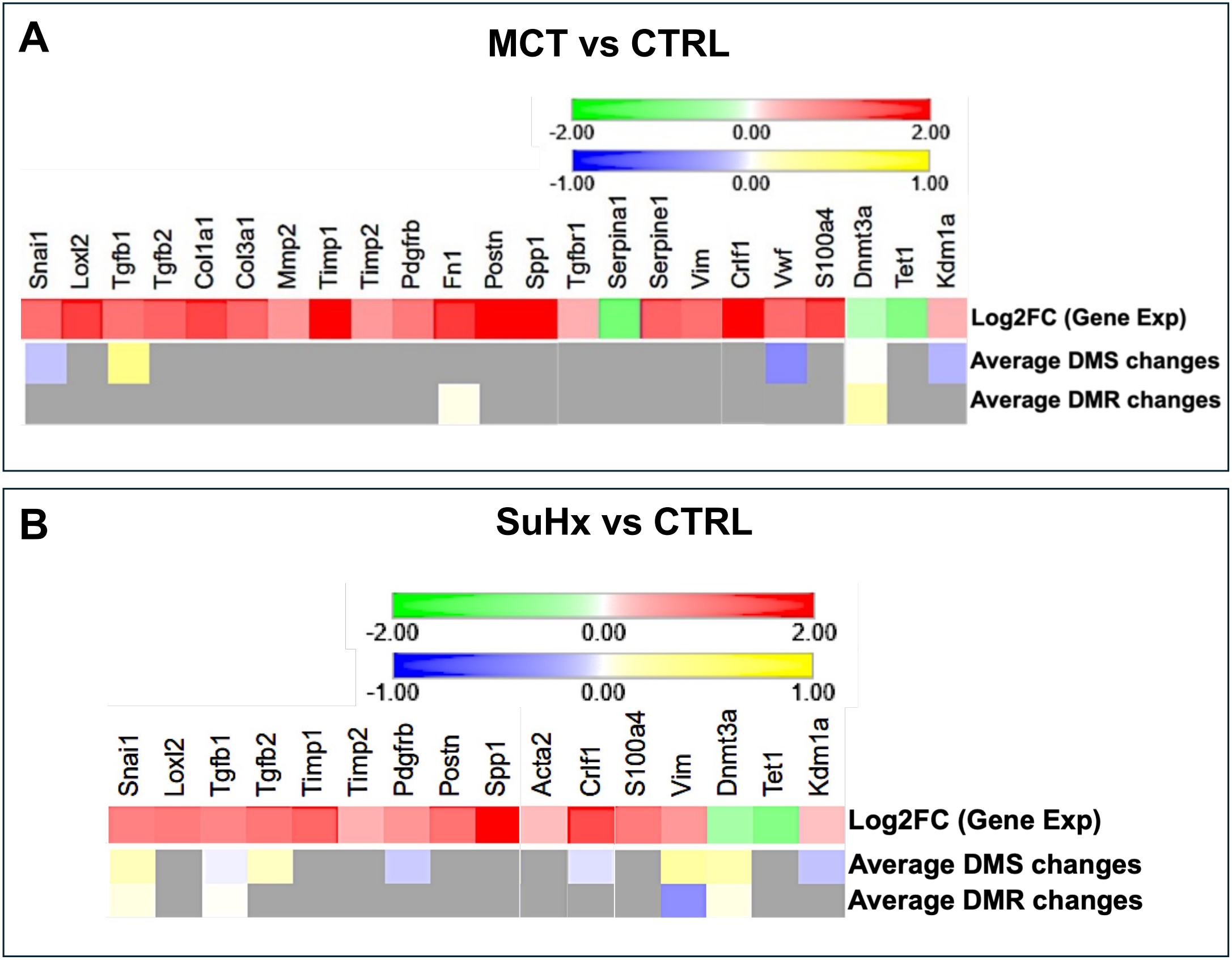
Integrated transcriptomic and DNA methylation profiles reveal remodeling-associated signatures in MCT and SuHx right ventricles. Integrated heatmaps of gene expression and DNA methylation changes in EndMT, FMT, fibrosis, vascular/ECM remodeling, and epigenetic regulatory genes in MCT (A) and SuHx (B) RVs. The top row shows log2 fold-change in gene expression, and lower rows summarize average DMS and DMR methylation changes. Gray boxes indicate genes or methylation categories without detectable changes. These data indicate coordinated pathological remodeling programs accompanied by locus-specific methylation changes in PH-associated decompensated RV remodeling.

This study provides the first-ever genome-wide DNA methylation map of RV tissue in experimental PH, demonstrating that both MCT and SuHx models undergo broad, bidirectional methylome remodeling that is distributed across the genome and enriched in noncoding regulatory regions, particularly intergenic and intronic loci. Integrated methylation and gene-expression analyses suggest that RV maladaptation is associated with coordinated epigenetic activation of EndMT, fibroblast activation, FMT, and ECM remodeling, while model-specific methylation patterns reflect distinct upstream disease mechanisms.

Several limitations warrant acknowledgment. RRBS preferentially captures CpG-dense regions and may miss functionally important methylation changes at enhancers and gene bodies in CpG-poor contexts; future studies using whole-genome bisulfite sequencing would provide more comprehensive coverage (15). Bulk tissue analysis cannot distinguish cell-type-specific methylation changes among cardiomyocytes, fibroblasts, endothelial cells, and immune cells; computational deconvolution or single-nucleus approaches will be needed to resolve this heterogeneity (16). Only male rats were studied; given known sex differences in RV adaptation in PAH, future work should include both sexes (3). Finally, the cross-sectional design cannot establish causality; longitudinal sampling and functional validation are needed.

In conclusion, these findings establish that RV failure in experimental PH is accompanied by genome-wide DNA methylation reprogramming, identify conserved and model-specific epigenetic signatures, and identify candidate regulatory loci for functional investigation as potential therapeutic targets.

## Notes

### Competing Interest Statement

The authors have declared no competing interest.

